# Fecal macronutrient loss uncouples body weight from metabolic health during hypercaloric feeding in Pompe disease

**DOI:** 10.64898/2026.12.01.770644

**Authors:** Melina C. Mancini, Cameron P. McCall, Douglas G. Mashek, Wojciech J. Grzesik, Kyle J. Bradberry, Candace R. Guerrero, Timothy D. Heden

## Abstract

Pompe disease is a glycogen storage disorder that results in autolysosomal glycogen accumulation due to genetic mutations in the acid alpha-glucosidase gene. Pompe disease promotes sarcopenic obesity and increases the prevalence of some cardiovascular risk factors, but the impact of diet on indices of metabolic health is not clear. Here we report that Pompe disease mice fed hypercaloric diets have attenuated body weight gain with reduced fat mass and lean mass. Mechanistically, the reduction in body weight gain was due to increased macronutrient loss in the feces, with no alterations in energy expenditure or food consumption. Despite body weight being comparable to eucaloric low-fat diet fed wildtype mice, male and female mice with Pompe disease fed a Western diet were glucose intolerant, had liver steatosis, and had an increased capacity for gluconeogenesis. Consistent with this, Pompe mice crossed into the db/db obese and diabetic mouse strain had reduced body weight and adiposity, but no improvements in blood glucose or hepatic steatosis. In conclusion, Pompe disease mice have some protection from hypercaloric feeding induced obesity, an effect due to increased fecal macronutrient loss. However, this protection from obesity does not improve metabolic health.

## Introduction

Glycogen is a highly branched polymer of glucose that has a central role in cell metabolism. Several proteins regulate glycogen synthesis, remodeling, and degradation, and a defect in any of these enzymes causes a glycogen storage disorder and metabolic issues [1]. Glycogenolysis takes place in two different cellular compartments including in the cytosol and is mediated by glycogen phosphorylase and debranching enzyme or in lysosomes/autolysosomes and is mediated by acid alpha glucosidase (GAA) [2]. GAA protein deficiency causes Pompe disease, or glycogen storage disease type 2, an inherited autosomal recessive disorder characterized by excessive glycogen buildup within lysosomes/autolysosomes that perturbs metabolism [3,4]. Loss of function of the GAA enzyme leads to multiple organ pathology with skeletal muscle, cardiac muscle, smooth muscles, brain, and liver being the most impacted [5]. The severity and clinical manifestation depend on the age of onset, with infantile onset Pompe disease being most severe and usually lethal if not treated [4,5]. Late onset Pompe disease is milder and usually develops in adulthood [4,5].

Individuals with Pompe disease experience numerous health challenges including proximal muscle weakness, fatigue, breathing difficulties, depression, anxiety, sleep apnea, chronic respiratory infections, oropharyngeal dysphagia, digestive issues, and abnormal body composition profiles (i.e., sarcopenic obesity) where patients have a normal body mass index but lower muscle mass, increased fat mass, and increased prevalence of cardiovascular risk factors [4–9]. Other than these issues, the metabolic health profile in Pompe disease has not been extensively studied in different contexts, with some studies showing opposing effects. For example, in one study, Pompe disease mice had better glucose tolerance compared to wildtype mice, an effect that was reversed when glycogen synthase was knocked out [10]. However, another study found Pompe disease mice tended to have worse glucose tolerance compared to wildtype mice, an effect that could be reversed with treatment with a small molecule inhibitor of glycogen synthase I [11]. Given the mix in findings between studies, it is not clear how Pompe disease impacts glucose tolerance. Additionally, other reports have shown that Pompe disease promotes mitochondrial dysfunction [12,13] and triglyceride accumulation [14], which may further worsen metabolic health and promote metabolic diseases such as hepatic steatosis. Nevertheless, a comprehensive characterization of metabolic health (i.e., glycemic control, insulin action, body weight, or liver triglycerides) in Pompe disease under different dietary conditions has not been performed. Therefore, the purpose of this study was to determine how indices of metabolic health are altered in a mouse model of Pompe disease under eucaloric or hypercaloric feeding.

## Results

### Pompe disease does not alter glycemic control in young mice on an eucaloric chow diet

A mouse model of Pompe disease (KO-GAA) that we developed and previously published was used [15]. The model was validated elsewhere [15] and here by measuring GAA activity in various tissues, including the heart, liver, and gastrocnemius skeletal muscle, three tissues that are known to be highly impacted by loss of GAA [4,10]. GAA activity was significantly reduced and barely detectable in the heart, liver, and gastrocnemius muscle of young (10-12 weeks of age) KO-GAA male mice, compared to wildtype (Wt) littermates (**Figure 1A-C**). At this age, body weight (**Figure 1D**) and liver weight (**Figure 1E**) were not altered, but heart weight was significantly greater in KO-GAA male mice (**Figure 1F**), consistent with previous reports of Pompe disease promoting cardiomegaly[16]. Next, several metabolic phenotyping tests were performed including glucose tolerance test, glycerol tolerance test, and glutamine tolerance test, but there were no significant differences between groups (**Figure 1G-1L**). We complemented these tests with glucose telemetry, a technique that involves implanting a continuous glucose monitor into the carotid artery of mice which then transmits blood glucose measurements every 2 min to a computer (**Figure 1M**). This technique did not reveal any significant differences in blood glucose control or average daily blood glucose levels over 24 hours in free-living, unstressed mice (**Figure 1N-O**). Taken together, these data suggest that relatively younger, male eucaloric chow fed Pompe disease mice are metabolically normal and healthy.

**Figure 1.**
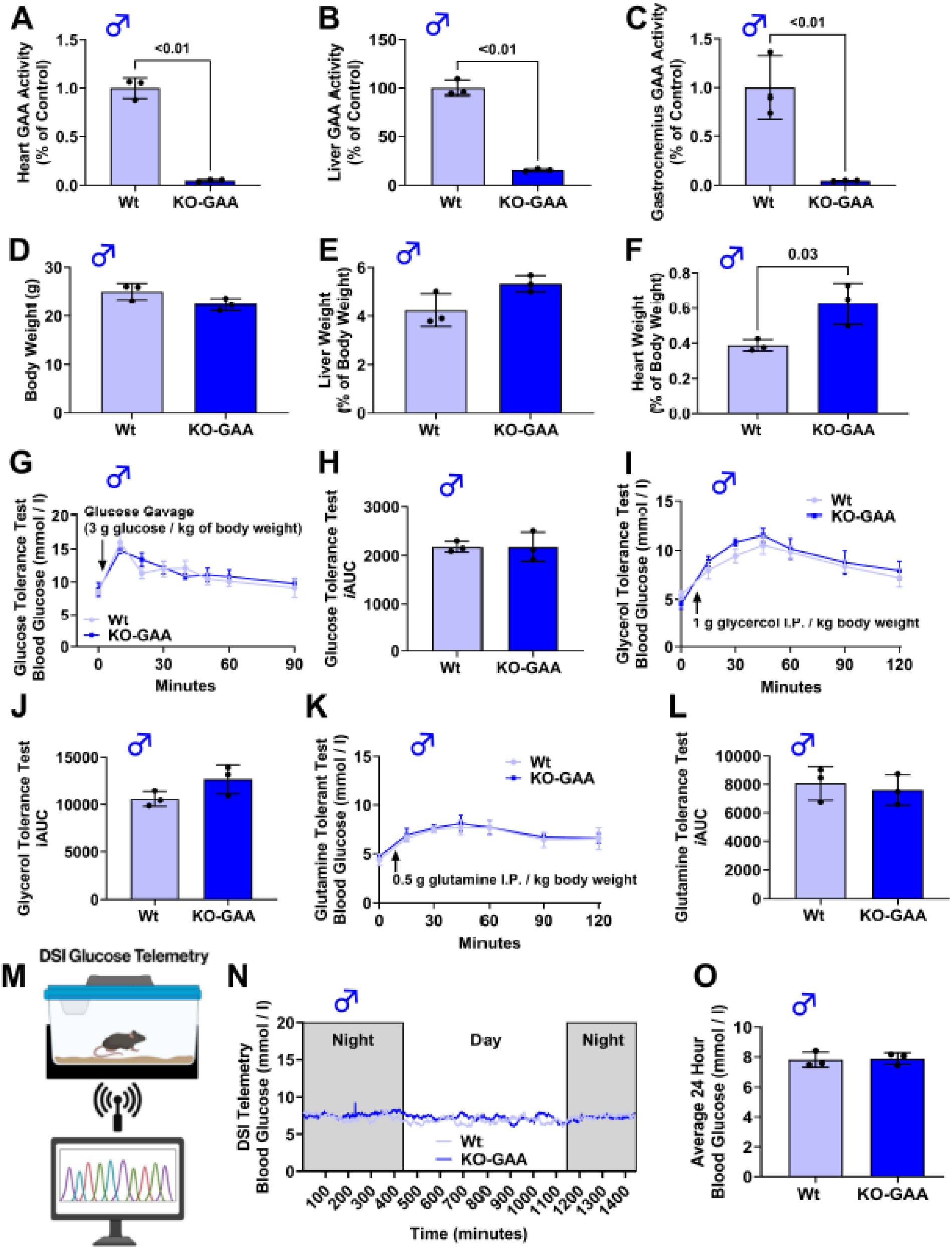
Young male mice with Pompe disease fed eucaloric chow diets have normal metabolism. **A-C.** Heart (A), liver (B), and gastrocnemius skeletal muscle (C) GAA activity in Wt or KO-GAA male mice fed a eucaloric standard chow diet. **D-F.** Body weight (D), liver weight (E), and heart weight (F) of male Wt or KO-GAA mice. **G-H.** A glucose tolerance test time course (G) and incremental area under the curve (*i*AUC, H). **I-J.** A glycerol tolerance test time course (I) and incremental area under the curve (J). **K-L.** A glutamine tolerance test time course (K) and incremental area under the curve (L). **M**. Schematic showing implanted glucose telemetry system sending signal from mouse to the computer so that blood glucose values can be measured under free-living conditions. **N.** Average free-living blood glucose time course over a 24-hour period. **O.** Average 24-hour blood glucose values. Data are presented as means ± S.D. An n = 3 mice per group were used.

### Pompe disease does not alter insulin action or glucose uptake in young mice on a eucaloric low-fat diet

To determine if Pompe disease alters insulin action or whole-body glucose flux, hyperinsulinemic-euglycemic clamps with tracer infusions were used. For this experiment, Wt or KO-GAA mice were fed a purified eucaloric low-fat diet (LFD) for 8 weeks prior to undergoing the experiment. Blood glucose and the glucose infusion rate was stable during the clamp period in both male (**Figure 2A-B**) and female (**Figure 2I-J**) mice, although there was no difference in average glucose infusion rate over this time period between groups (**Figure 2C and 2K**), indicating no difference in insulin action. Plasma insulin increased during the clamp but was not different between groups (**Figure 2D and 2L**). The rate of glucose appearance was reduced under basal conditions in KO-GAA male mice, but not KO-GAA female mice, indicating that loss of glycophagy might impair glucose output from glycogenolysis in the liver, kidney, and/or small intestine in male mice (**Figure 2E and 2M**). Under clamp conditions, when glycogenolysis is reduced, differences in the rate of glucose appearance between Wt and KO-GAA mice disappeared. There was no difference between Wt and KO-GAA mice in the rate of glucose disposal under basal or clamp conditions (**Figure 2F and 2N**), and consistent with this, glucose uptake in various tissues was not different between groups (**Figure 2G and 2O**). In male mice, but not female mice, the incorporation of the glucose tracer into non-glycolysis fractions, such as glycogen, was greater in KO-GAA male mice compared to Wt mice (**Figure 2H and 2P**). Overall, these data suggest that Pompe disease does not alter insulin action in young mice fed a purified eucaloric LFD, while glucose fluxes are modestly altered in male mice, but not female mice.

**Figure 2.**
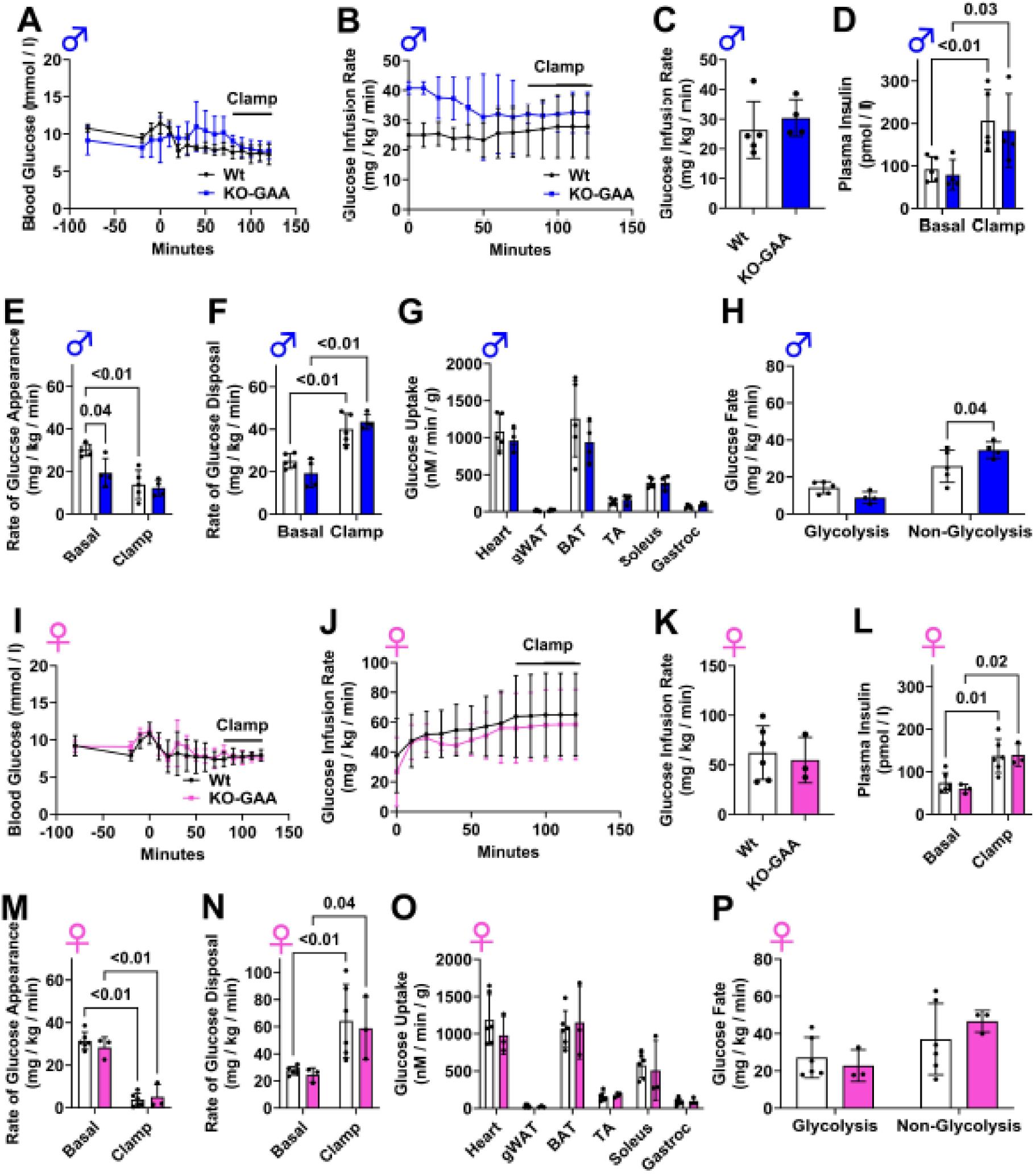
Hyperinsulinemic-euglycemic clamp with tracers. **A, I**. Blood glucose concentrations during the entire 2-hour clamp procedure in male (A) and female (I) mice. **B, J**. The glucose infusion rate at each time point during the entire 2-hour clamp procedure in male (B) and female (J) mice. **C, K**. The average glucose infusion rate during steady state conditions during the last 40 minutes of the clamp procedure in male (C) and female (K) mice. **D, L**. Plasma insulin concentrations during basal and clamp conditions in male (D) and female (L) mice. **E, M**. The rate of glucose appearance under basal and clamp conditions in male (E) and female (M) mice. **F, N**. The rate of glucose disposal under basal and clamp conditions in male (F) and female (N) mice. **G, O**. Glucose uptake in a variety of tissues during the clamp procedure in male (G) and female (O) mice. **H, P**. Glucose fate into glycolysis or non-glycolysis products during the clamp procedure in male (H) and female (P) mice. Data are presented as means ± S.D. Wt males: n = 5, KO-GAA males: n = 4, Wt females: n = 6, KO-GAA females: n = 3.

### Impact of a Western diet on GAA activity, *Gaa* mRNA abundance, and glycogen content in various tissues

Next, the mice were fed either a purified eucaloric LFD or a high-fat and high-sucrose Western diet (WD) for 12-weeks to induce obesity, fatty liver, and prediabetes (**Figure 3A**). In addition, and to assess metabolic health, various metabolic tests were performed throughout the 12-week period (**Figure 3A**). GAA activity, mRNA abundance, and glycogen content were also assessed to determine how diet impacts these markers. In KO-GAA mice, GAA activity was barely detectable and significantly reduced in the liver and gastrocnemius muscle compared to Wt mice (**Figure 3B and 3C**). GAA activity was modestly reduced in the liver of WD fed Wt male (**Figure 3B**) and female (**Figure 3C**) mice compared to LFD fed Wt male or female mice. GAA activity in the gastrocnemius muscle was elevated in male Wt mice on the WD (**Figure 3B**) but was not altered in female Wt mice (**Figure 3C**). Consistent with GAA activity, GAA mRNA abundance in liver, heart, and gastrocnemius muscle was significantly reduced and barely detectable in KO-GAA mice (**Figure 3D and 3E**). In male Wt mice, the WD increased GAA mRNA abundance in the gastrocnemius muscle (**Figure 3D**), while in female Wt mice the WD modestly increased GAA mRNA abundance in the heart (**Figure 3E**). The lack of GAA enzyme in KO-GAA mice results in the inability to break down lysosomal glycogen. As a consequence, glycogen content was significantly elevated in the liver, heart, and gastrocnemius muscle of all KO-GAA mice, regardless of diet (**Figure 3F and 2G**). In the liver of Wt male mice fed the WD, glycogen content was significantly reduced compared to the liver of Wt male mice fed the LFD (**Figure 3F**). In Wt female mice, the WD significantly increased glycogen content in the gastrocnemius muscle compared to Wt mice fed the WD (**Figure 3G**). Periodic Acid Schiff staining without (PAS) or with prior diastase treatment (D-PAS) revealed glycogen accumulated in the liver of KO-GAA male and female mice (**Figure 3H**), which is consistent with the glycogen biochemical assay (**Figure 3F and 3G**).

**Figure 3.**
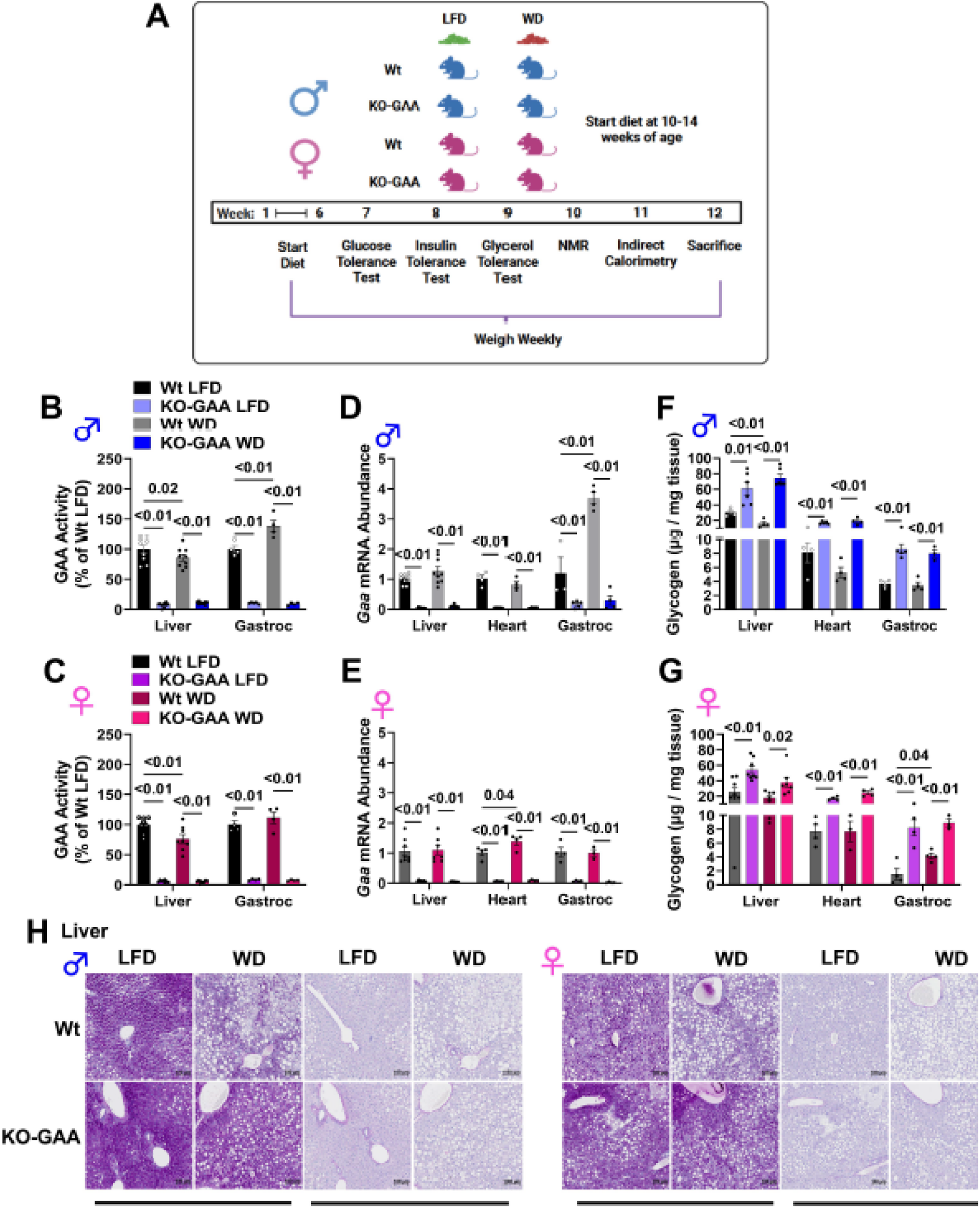
Pompe mouse tissues accumulate glycogen during LFD and WD feeding. **A**. Schematic showing study design. Male and female Wt or KO-GAA mice were fed a purified low-fat diet (LFD) or Western diet (WD), starting at 10 to 14 weeks of age. Starting after 7 weeks of diet, all the mice were submitted to weekly metabolic tests in the following weeks: (week 7) glucose tolerance test, (week 8) insulin tolerance test, (week 9) glycerol tolerance test, (week 10) nuclear magnetic resonance for body composition (NMR), and (week 11) Promethion indirect calorimetry. At week 12 all the mice were sacrificed. Body weight was recorded once weekly. **B-C**. GAA activity in liver and gastrocnemius (gastroc) muscle. **D-E**. *Gaa* mRNA abundance in liver, heart, and gastroc muscle. **F-G**. Glycogen content in liver, heart, and gastroc muscle. **H)** Periodic Acid Schiff (PAS) staining, without (PAS) or with prior diastase treatment (D-PAS), in liver sections from the mice. Data are presented as means ± S.D. The sample size for each group ranged between an n = 3-9.

### Western diet induced body weight gain is attenuated in Pompe disease

Body weight gain was significantly greater in male and female WD fed Wt mice compared to male and female LFD fed Wt mice, while body weight gain was attenuated in KO-GAA mice fed the WD (**Figure 4A-B**). A body composition analysis along with liver lipid analysis revealed that all male and female mice fed the WD, regardless of genotype, had increased fat mass and liver triglyceride content (**Figure 4C, D, F, and G**). Male KO-GAA mice fed the WD had lower fat mass compared to Wt male mice fed the WD, although liver triglyceride was not different between Wt and KO-GAA mice fed the WD (**Figure 4C-D**). Lean mass was significantly reduced in both male and female KO-GAA mice compared to Wt mice, regardless of diet consumed (**Figure 4C and 4F**). Fluid mass increased with WD feeding in male Wt mice, but not female mice (**Figure 4C and 4F**). Female KO-GAA mice fed the LFD had higher liver triglyceride content compared to Wt mice fed the LFD (**Figure 4G**). In males, the WD increased serum total cholesterol, regardless of genotype, but did not impact serum triglycerides (**Figure 4E**). In females, serum cholesterol increased with a WD in both Wt and KO-GAA mice, but the increase was larger in Wt mice (**Figure 4H**). Serum triglycerides were not altered in female mice, regardless of diet or genotype. Hematoxylin and Eosin (H&E) imaging did not reveal notable morphological differences between genotypes but was able to visualize the excess lipid droplets with WD feeding (**Figure 4I**). Trichrome staining did not reveal any significant differences in liver fibrosis between the groups. Collectively, these data suggest that Pompe disease attenuates body weight gain during hypercaloric WD feeding in mice, an effect due to reduced fat and lean mass, but this does not prevent excess fat accumulation and metabolic associated steatotic liver disease.

**Figure 4.**
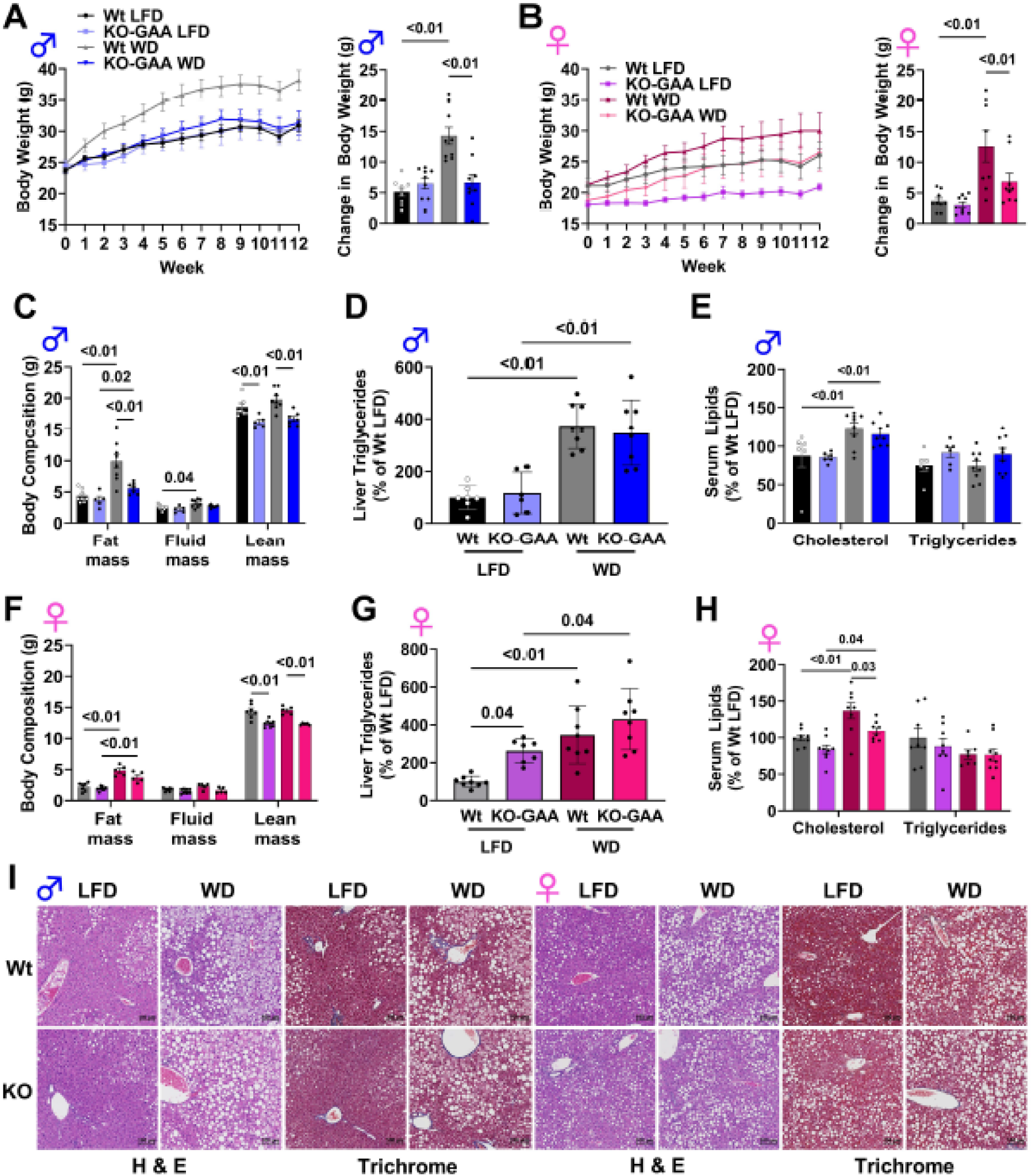
Pompe disease mice are protected from WD induced obesity but not hepatic steatosis. **A-B**. Body weight time course and body weight gain in male (A) and female (B) mice over 12 weeks of purified LFD or WD. **C and F**. Body composition of males (C) and females (F) measured by nuclear magnetic resonance at week 11. **D and G.** Liver triglyceride content in male (D) and female (G) mice. **E and H.** Serum total cholesterol and triglyceride content in male (E) and female (H) mice. **I.** Liver Hematoxin and Eosin (H&E) and Trichrome staining in liver sections. Data are presented as means ± S.D. The sample size for each group ranged between an n = 5-9.

### Energy expenditure is not altered in Pompe disease mice

To determine if differences in body weight gain were due to altered energy expenditure, mice were placed in the Promethion Metabolic Cages. In both male and female mice, KO-GAA did not significantly alter oxygen consumption or energy expenditure, regardless of diet (**Figure 5A-F**). In female mice fed the WD and during the daytime, average oxygen consumption and energy expenditure were significantly greater in Wt WD fed mice compared to Wt LFD fed mice (**Figure 5E-F**). The Promethion unit also provided data on substrate oxidation (respiratory exchange ratio or RER), physical activity, and food and water intake. KO-GAA did not alter RER, physical activity levels, or food and water intake (**Figure 5G-N**). Male Wt and KO-GAA mice fed the WD had a lower average RER during the night compared to male Wt and KO-GAA mice fed the LFD, while during the day only Wt mice fed the WD had a lower RER compared to Wt mice fed the LFD (**Figure 5G**). These effects disappeared during overnight fasting. Similarly to males, female Wt and KO-GAA mice fed the WD had lower RER during the night compared to female Wt and KO-GAA mice fed the LFD (**Figure 5I**). Together, these data suggest that lower body weight gain in Pompe disease mice consuming a WD is not due to altered energy expenditure, food intake, or physical activity levels.

**Figure 5.**
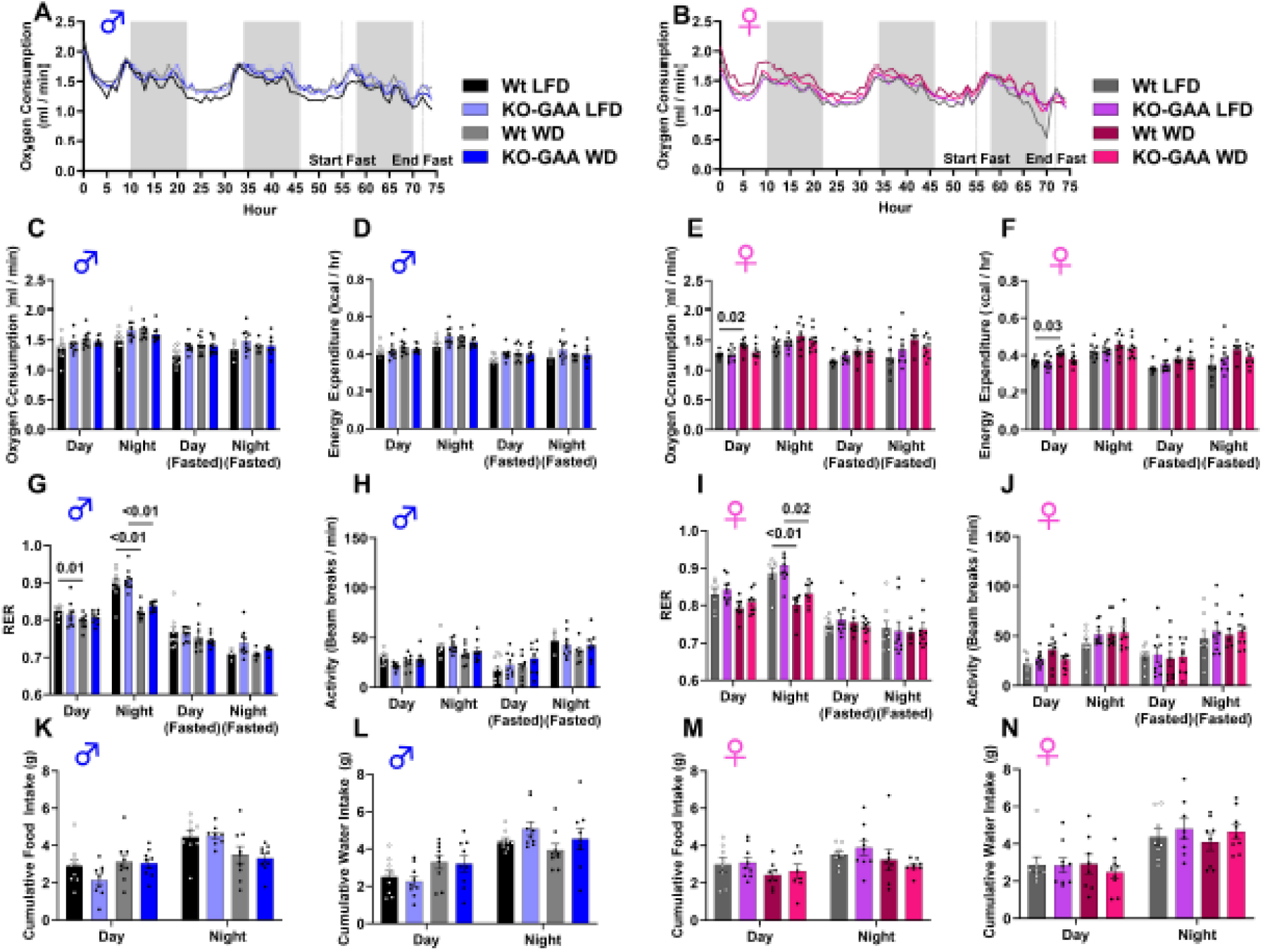
Pompe disease does not alter energy expenditure, substrate oxidation, physical activity, or food intake. **A-B**. Oxygen consumption time course for males (A) and females (B). Sections in white represent the light cycle, while sections in grey represent the dark cycle. Mice were fasted (time in between dashed lines) by removing food at 55 hours of testing and re-fed at 72 hours of testing. **C-F**. Average 24-hour oxygen consumption rates (C, E) or energy expenditure (D, F) during the day and night or under fed or fasted conditions. **G-J**. Average 24-hour respiratory exchange ratio (RER) (G, I) or daily physical activity (beam breaks) (H, J) during the day and night or under fed or fasting conditions. **K-N**. Cumulative food (K, M) and water intake (L,N) during the day and night while testing within the Promethion Metabolic Cages. Data are presented as means ± S.D. The sample size for each group ranged between an n = 8-9.

### Pompe disease increases feces macronutrient content during high-fat diet feeding

Given that mice with Pompe disease were protected from body weight gain during WD feeding, an effect that was independent of altered energy expenditure or food intake, it was next tested if Pompe disease alters macronutrient absorption. To accomplish this, feces from Wt and KO-GAA male and female mice fed the WD were collected and analyzed for free glucose, glucose released from complex carbohydrate, triglyceride, and protein. In male mice, feces free glucose, complex carbohydrate, triglyceride, and protein content were all significantly higher in KO-GAA mice fed the WD compared to Wt mice fed the WD (**Figure 6A-D**). In female mice, feces complex carbohydrate, triglyceride, and protein were all significantly higher in KO-GAA mice fed the WD, while feces free glucose was not significantly different between the groups (**Figure 6E-H**). These data suggest inefficient macronutrient absorption likely reduces weight gain during WD feeding in Pompe disease.

**Figure 6.**
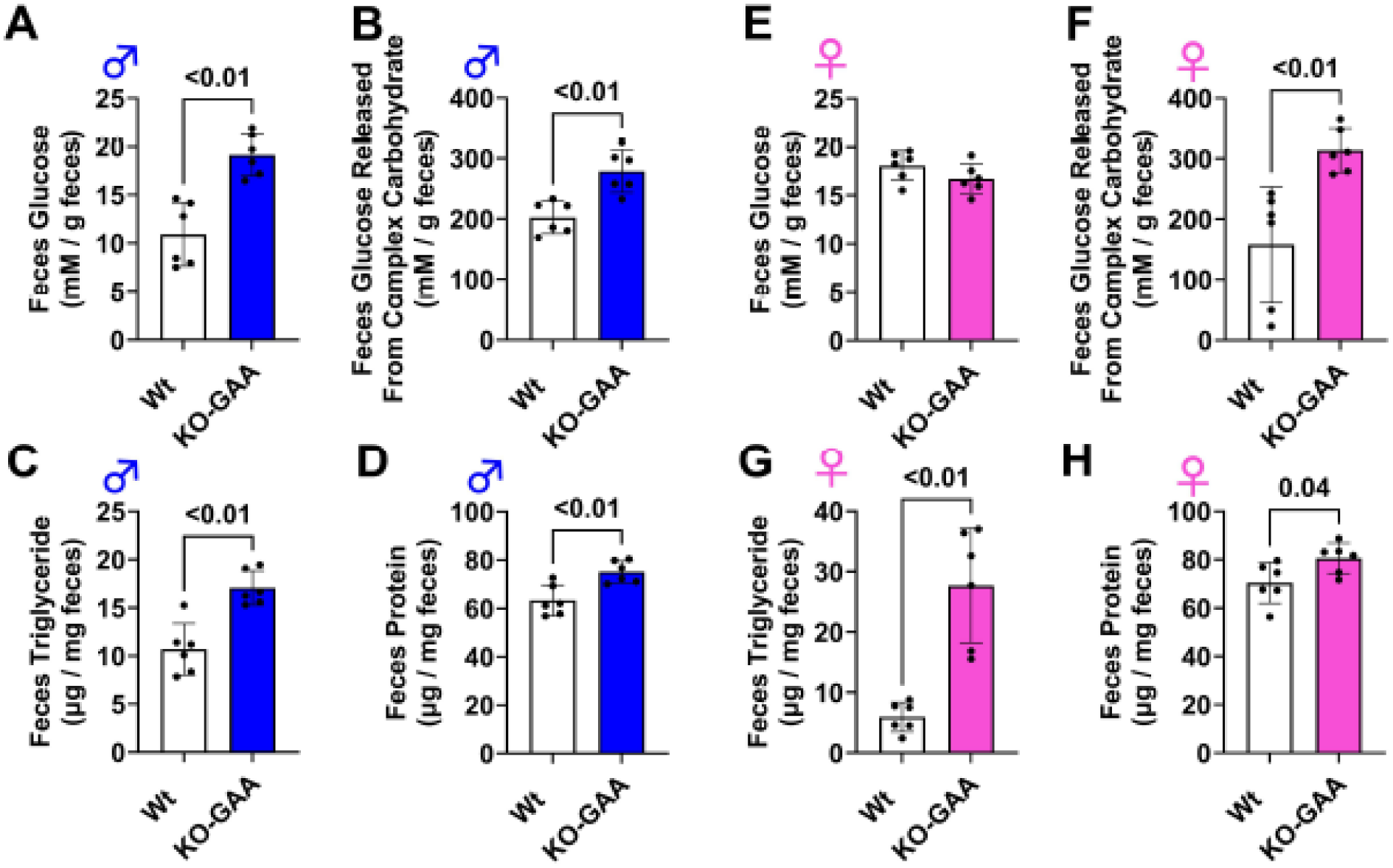
Feces macronutrient content is higher in Pompe disease mice fed a WD. **A**. Feces free glucose content in Wt and KO-GAA male mice fed the WD. **B**. Feces free glucose released from complex carbohydrate in Wt and KO-GAA male mice fed the WD. **C**. Feces triglyceride content in Wt and KO-GAA male mice fed the WD. **D**. Feces protein content in Wt and KO-GAA male mice fed the WD. **E**. Feces free glucose content in Wt and KO-GAA female mice fed the WD. **F**. Feces free glucose released from complex carbohydrate in Wt and KO-GAA female mice fed the WD. **G**. Feces triglyceride content in Wt and KO-GAA female mice fed the WD. **H**. Feces protein content in Wt and KO-GAA female mice fed the WD. Data are presented as means ± S.D. The sample size for each group was an n = 6.

### Liver, small intestine, and kidney alterations in Pompe disease

Next, to develop a better understanding of why mice with Pompe disease may have altered nutrient absorption in the gut, we examined metabolic alterations related to digestion and absorption in the liver, upper small intestine, and kidney of Wt and KO-GAA male mice fed a chow diet. Liver metabolomics revealed that the bile acids (involved in emulsifying lipid in the gut to allow digestive enzymes more access to degrade them and make them more absorbable) taurocholic acid and tauromuricholic acid were significantly reduced in KO-GAA mouse liver (**Figure 7A**). However, lower abundance bile acids were not altered (**Figure 7B**). Next, the upper portion of the small intestine (duodenum area) was analyzed. Pompe mice had higher glycogen content in the duodenum region of the small intestine (**Figure 7C**). H&E images of the small intestine revealed morphology differences including smaller villi in Pompe disease mice, which suggest a smaller surface area to absorb nutrients (**Figure 7D-E**). PAS staining, with or without diastase pretreatment, revealed that glycogen accumulated in the outer longitudinal smooth muscle layer of the small intestine (black arrows), while no noticeable differences in PAS staining were observed in the villi (**Figure 7E**). The protein abundance of solute carrier family 6 member 19 (SLC6A19, neutral amino acid transporter, also known as BOAT1), cluster of differentiation 36 (CD36, fatty acid transporter), and glycosylated solute carrier family 2 member 2 or glucose transporter type 2 (SLC2A2 or GLUT 2, glycosylated form is active form) were not altered (**Figure 7F**), indicating alterations in these enzymes likely do not contribute to reduced nutrient absorption. There was a reduction in nonglycosylated (inactive) abundance of SLC2A2, although the relevance of this is unknown. In the kidney, glycogen content measured with a glycogen biochemical assay was not altered (**Figure 7G**), while PAS staining supported these findings and did not reveal alterations in glycogen staining (**Figure 7H**). No obvious morphological differences were noted in H&E images of the medulla or cortex regions of the kidney between Wt and KO-GAA mice (**Figure 7H**). However, the protein abundance of sodium glucose cotransporter 2 (SGLT2) in the kidney of KO-GAA mice was reduced, suggesting a reduced capacity to reabsorb glucose (**Figure 7I**). Overall, Pompe disease mice had smaller villi and reduced abundance of a glucose transporter in the kidney, which may contribute to reduced nutrient absorption and attenuation of body weight gain. Moreover, it is possible the increase in feces triglyceride content is due to reduced bile acids.

**Figure 7.**
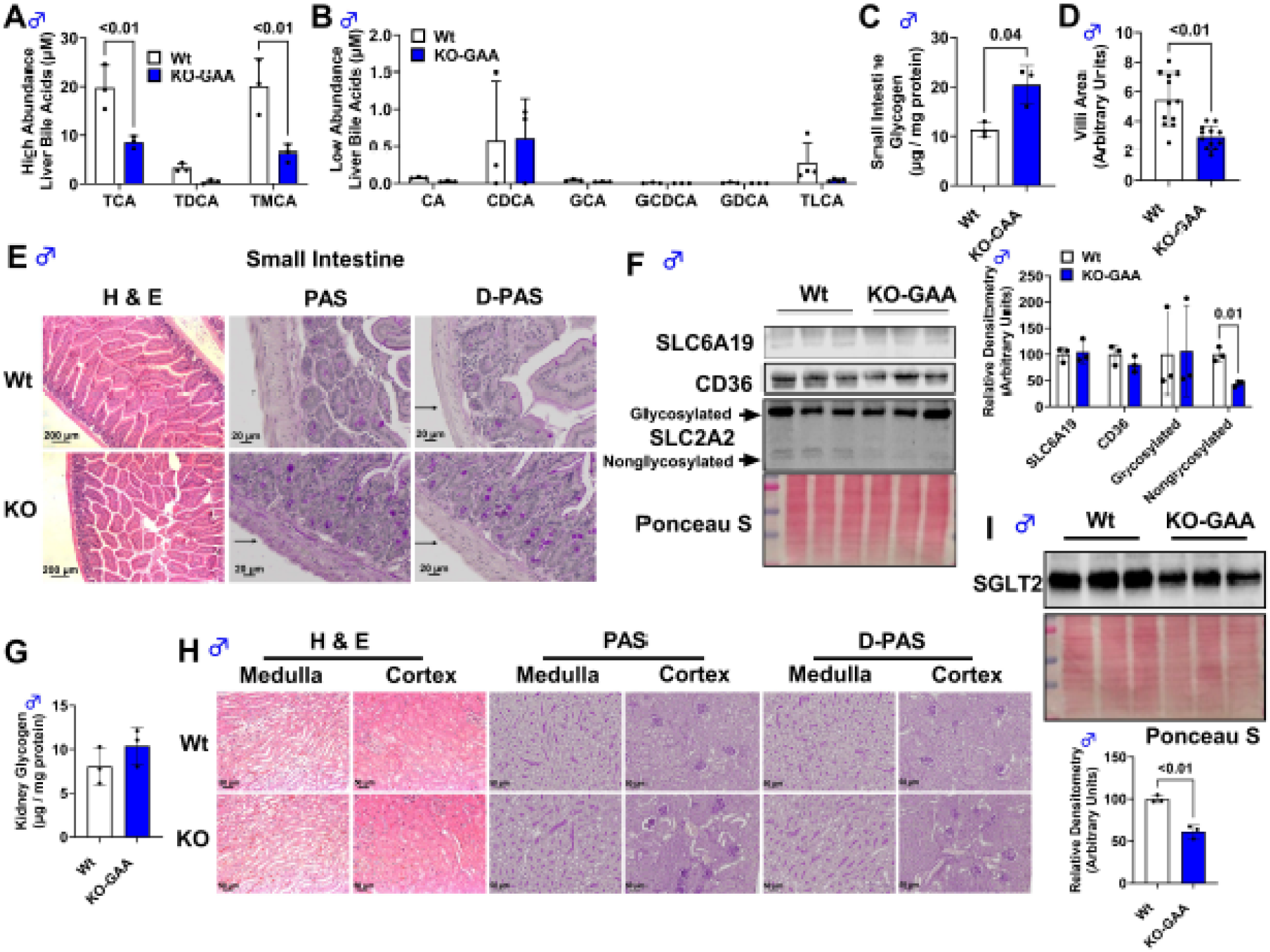
Pompe disease alters hepatic bile acids, intestinal villi, and kidney glucose transporter abundance in male mice fed standard chow diets. **A**. Liver content of high abundant bile acids including taurocholic acid (TCA), taurodeoxycholic acid (TDCA), and tauromuricholic acid (TMCA) from male mice fed a standard chow diet. **B**. Liver content of low abundance bile acids including cholic acid (CA), chenodeoxycholic acid (CDCA), glycocholic acid (GCA), glycochenodeoxycholic acid (GCDCA), glycodeoxycholic acid (GDCA), and taurolithocholic acid (TLCA) from male mice fed a standard chow diet. **C**. Small intestine glycogen content in male mice fed a standard chow diet. **D**. Quantification of villi area of the small intestine in male mice fed a standard chow diet, measured with Image J software. **E**. H&E, PAS, and diastase pretreatment prior to PAS (D-PAS) staining images of the duodenum portion of the small intestine in male mice fed a standard chow diet.. The black arrow is pointing to where the smooth muscle of the intestine is, and the only site where glycogen levels appeared to be altered. **F**. The protein abundance (densitometry) of SLC6A19, CD36, and SLC2A2 in the duodenum portion of the small intestine in male mice fed a standard chow diet.. **G**. Glycogen content of the kidney in male mice fed a standard chow diet.. **H**. H&E, PAS, and D-PAS staining images of the renal medulla and renal cortex areas of the kidney, and the protein abundance (densitometry) of kidney SGLT2, in male mice fed a standard chow diet. Data are presented as means ± S.D. All data are from younger (10–12-week-old) male mice fed standard chow diets. The sample size for each group is n = 3.

### Impact of Pompe disease on glycemic control, insulin action, and gluconeogenesis during WD

To assess indices of glycemic control various tolerance tests were performed. In male mice, WD feeding, compared to LFD feeding, worsened glucose tolerance and resulted in higher blood glucose values in both Wt and KO-GAA mice as assessed by the incremental area under the curve as well as individual time points during the test (**Figure 8A**). Although the incremental area under the curve (*i*AUC) did not reveal any significant differences between genotypes, there were significant differences in individual time points. Specifically, at time point 30, 60, and 90 blood glucose was significantly greater in KO-GAA mice fed the LFD compared to Wt mice fed the LFD. Moreover, at time point 90 blood glucose values were greater in KO-GAA mice fed the WD compared to Wt mice fed the WD. The lack of a significant effect in the *i*AUC between genotypes was likely due to the fact that fasting glucose was modestly higher in KO-GAA mice, and since the *i*AUC accounts for differences in baseline glucose, the result was no difference in *i*AUC. In female mice, Wt or KO-GAA mice fed the WD had a higher iAUC compared to Wt or KO-GAA mice fed the LFD, indicating worse glucose tolerance (**Figure 8B**). The female Wt mice fed the WD not only had a higher *i*AUC but also had higher blood glucose at time points 15, 30, and 60 after the glucose gavage compared to Wt mice fed the LFD. The female KO-GAA mice fed the WD had a higher blood glucose at time point 30 min post gavage compared to KO-GAA mice fed the LFD, while no other differences were observed at other time points. Together, these data suggest that relatively older male, but not female, Pompe disease mice on LFD or WD for a longer duration, have a moderately worse glycemic control.

**Figure 8.**
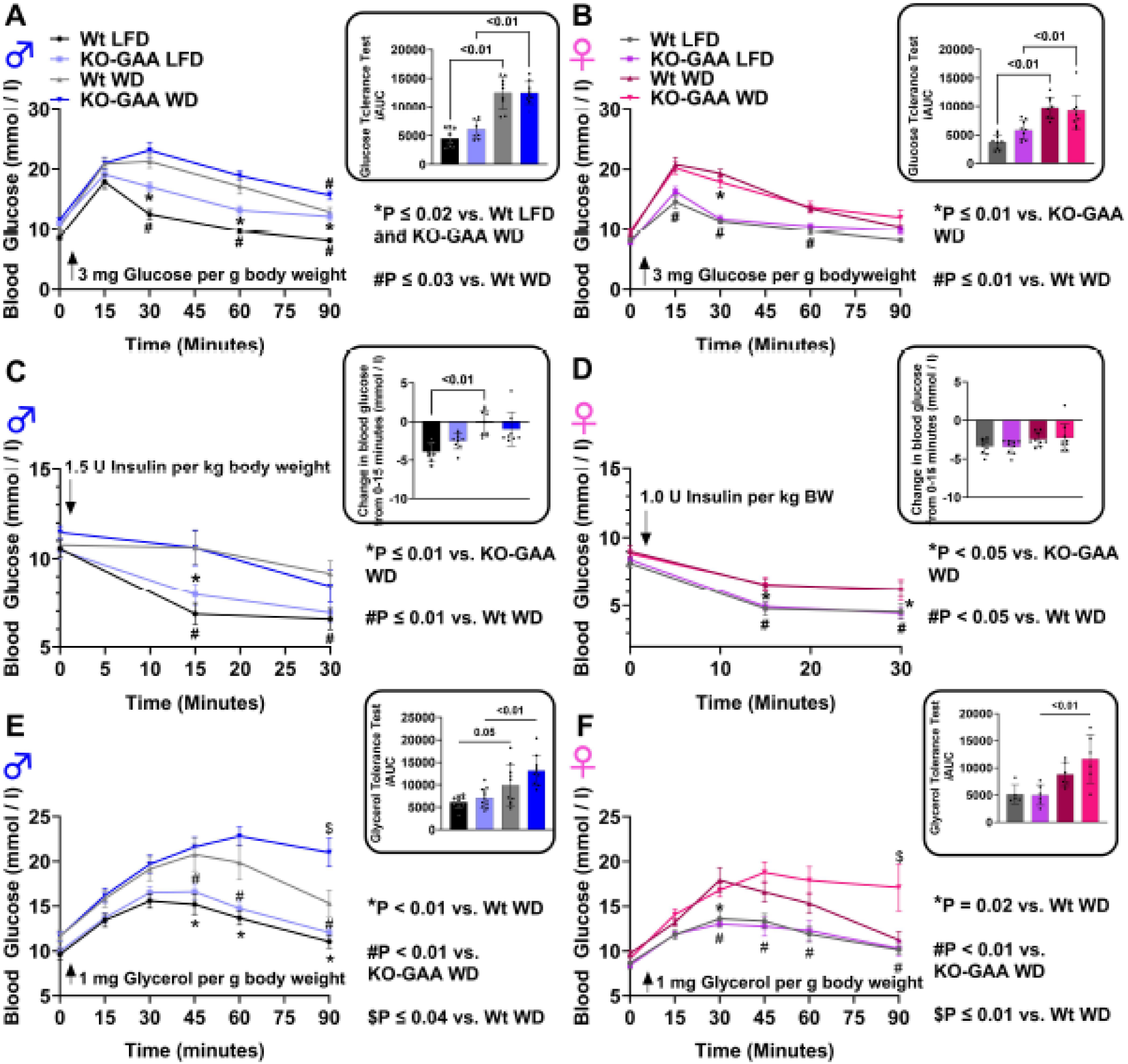
Impact of Pompe disease and diet on glycemic control, insulin action, and hepatic gluconeogenesis. **A-B**. Glucose tolerance test in male (A) and female (B) mice during LFD or WD. Mice were given an oral gavage of 3 mg of glucose per g of body weight. **C-D**. Insulin tolerance test in male (C) and female (D) mice during LFD or WD. Male mice were I.P. injected with 1.5 units of insulin per kg of body weight and female mice were injected with 1 unit of insulin per kg of body weight after a 2 hour fast. **E-F**. Glycerol tolerance test in male (E) and female (F) mice. Mice were I.P. injected with 1 mg of glycerol per g of body weight after a 5 hour fast. Data are presented as means ± S.D. The sample size for each group was an n = 9.

To determine if alterations in glycemic control were due to changes in insulin action, insulin tolerance tests were performed. In male Wt mice fed the WD, the drop in blood glucose from baseline to 15 minutes post insulin injection was less compared to Wt mice fed the LFD, which indicates worse insulin action (**Figure 8C**). Consistent with this, 15 minutes post insulin injection blood glucose was significantly lower in Wt mice fed the LFD compared to WD fed mice. In male KO-GAA mice fed the LFD, the drop in blood glucose from baseline to 15 minutes post insulin injection was significant at only the 15 minutes time point post insulin injection. Genotype did not impact insulin action in male mice fed the WD. In female mice, blood glucose at the time points 15 and 30 minutes post insulin injection were significantly lower in Wt and KO-GAA mice fed the LFD compared to WD fed mice, while no genotype differences existed (**Figure 8D**).

Glycerol tolerance tests were used to probe hepatic gluconeogenesis, which is known to be the preferred substrate for hepatic gluconeogenesis[17]. In male mice, during the glycerol tolerance test blood glucose was higher in Wt and KO-GAA male mice fed the WD at time points 45, 60 and 90 min post glycerol injection compared to Wt and KO-GAA mice fed the LFD (**Figure 8E**), which is consistent with previous reports indicating a Western diet and obesity promotes gluconeogenesis that contributes to hyperglycemia[18]. Similarly, the *i*AUC was greater in male Wt and KO-GAA mice fed the WD compared to male Wt and KO-GAA mice fed the LFD. Despite no significant differences in the *i*AUC, blood glucose at 90 min post glycerol injection was higher in KO-GAA mice fed the WD compared to Wt mice fed the WD. In female mice, the glycerol tolerance test iAUC was greater in KO-GAA mice fed the WD compared to KO-GAA mice fed the LFD, while no other significant differences were observed (**Figure 8F**). In female Wt mice fed the LFD, blood glucose at 30 min post glycerol injection was lower compared to Wt mice fed the WD. In female KO-GAA mice fed the LFD, blood glucose at 30, 45, 60, and 90 min post glycerol injection was significantly lower compared to KO-GAA mice fed the WD. At 90 min post glycerol injection, blood glucose was significantly greater in KO-GAA female mice fed the WD compared to female Wt mice fed the WD. Overall, these data indicate that KO-GAA mice that consume a WD have a greater capacity to perform gluconeogenesis from glycerol.

### Impact of Pompe disease on body weight and metabolic health in leptin receptor defective db/db mice

Since Pompe disease attenuated body weight gain in mice fed the hypercaloric WD, it was next tested if a similar effect could be observed in Pompe disease mice with the homozygous spontaneous *Lepr^db* mutation (i.e. db/db mice), which causes hyperphagia and diabetes. The KO-GAA mice were crossed with db/+ mice to generate male and female KO-GAA x db/db mice. Male KO-GAA x db/db mice had modest, but significantly lower body weight compared to Wt x db/db mice (**Figure 9A**). Reduced body mass coincided with reduced gonadal white adipose tissue mass (**Figure 9B**) but did not result in an improvement in serum glucose levels (**Fig, 9C**) or liver triglyceride content (**Figure 9D**) after a short four hour fast. However, KO-GAA x db/db male mice did have significantly higher liver triglyceride content compared to Wt x db/db mice. Similarly, female KO-GAA x db/db mice had a modest reduction in body weight (**Figure 9E**), liver weight, and gonadal white adipose tissue (**Figure 9F**), but this did not result in improvements in serum glucose or liver triglyceride content (**Figure 9G-H**). Overall and consistent with WD fed mice, Pompe disease attenuates body weight during hypercaloric feeding induced by a defective leptin receptor, effects that are uncoupled from indices of metabolic health.

**Figure 9.**
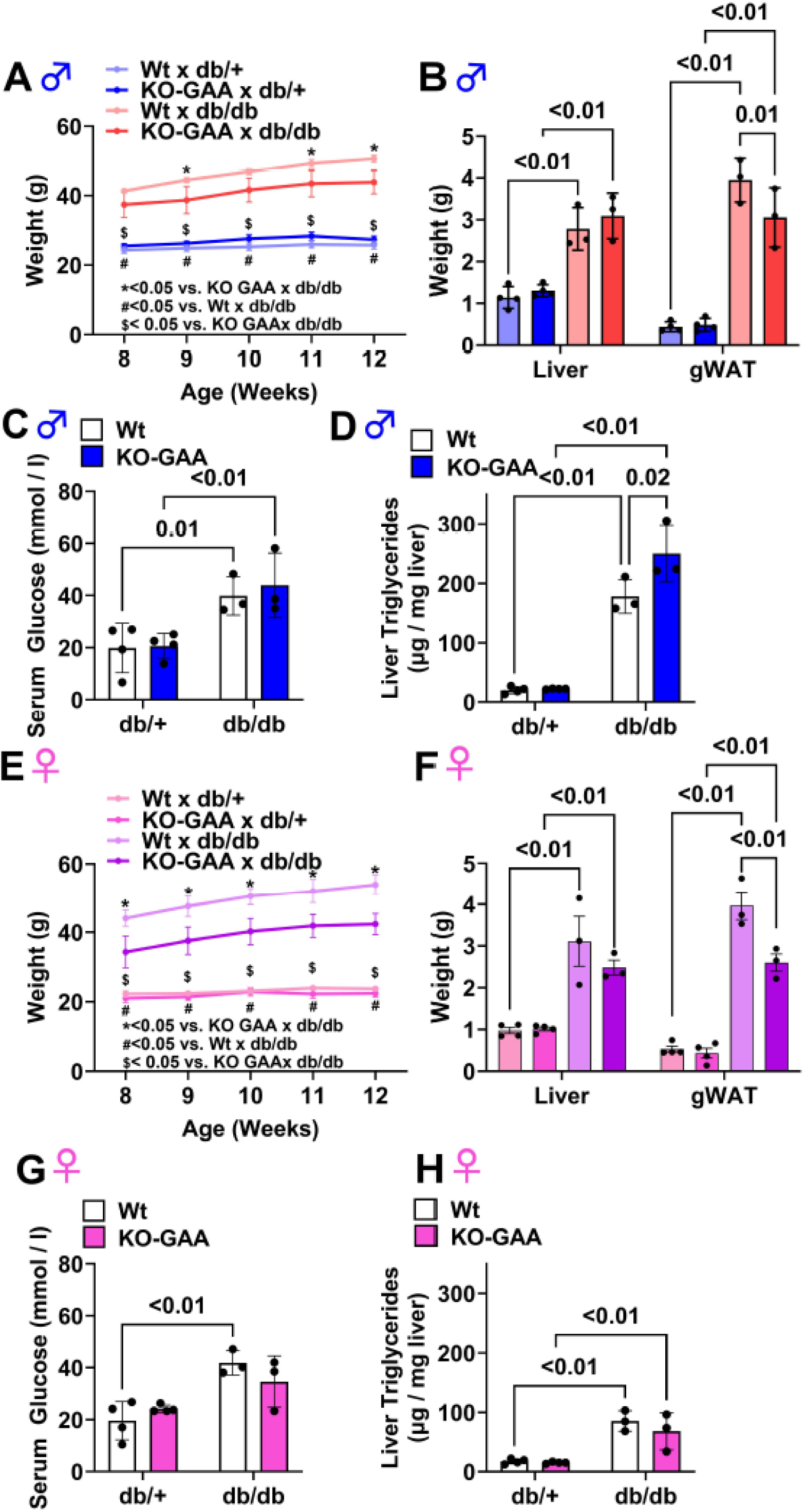
KO-GAA mice crossed onto the db/db mouse strain have reduced body weight without improvements in metabolic health. **A**. Body weight time course in male mice. **B**. Liver and gonadal white adipose tissue weight (gWAT) from male mice. **C**. Serum 4 hour fasting blood glucose concentrations from male mice. **D**. Liver triglyceride content in male mice. **E**. Body weight time course in female mice. **F**. Liver and gonadal white adipose tissue weight (gWAT) from female mice. **G**. Serum 4 hour fasting blood glucose concentrations from female mice. **H**. Liver triglyceride content in female mice. Data are presented as means ± S.D. The sample size for each group ranged from n = 3-4 mice per group.

## Discussion

This is the first report to show that mice with Pompe disease are protected from hypercaloric feeding induced obesity, an effect associated with higher loss of macronutrients in the feces, with no change in energy expenditure or food intake (**Figure 10**). This lack of change in energy expenditure we observed is consistent with another report [11]. Nevertheless, despite lower body mass, indices of metabolic health, such as glucose tolerance, insulin action, or liver triglycerides were not corrected in Pompe disease mice with hypercaloric feeding, indicating that metabolic disturbances are uncoupled from body weight in Pompe disease. These metabolic disturbances were associated with reduced lean mass, which may contribute to the lack of improvement of metabolic health when body weight gain was attenuated with hypercaloric feeding.

The mechanism by which Pompe disease increases fecal macronutrient content during hypercaloric feeding is not entirely clear. Numerous enzymes in the digestive tract break down complex dietary macronutrients into simpler forms, including bile acids, pancreatic amylase, maltase, and sucrase, to name a few. This process is critical to generate simple macronutrients that can be easily absorbed through the various transporters in the enterocyte [19,20]. We found that male mice with Pompe disease have reduced liver taurocholic acid and tauromuricholic acid levels, enzymes that help to emulsify dietary fats to make them easier to absorb in the small intestine [21]. Bile acids are synthesized from cholesterol in hepatocytes, and once produced they are shuttled into the gall bladder and stored prior to being released into the small intestine after a meal [21]. Thus, reduced hepatocyte bile acid synthesis may contribute to the increase in feces triglyceride content that we observed. Additionally, there was no change in the protein abundance of the fatty acid transporter CD36, the neutral amino acid transporter SLC6A19, or active glucose transporter SLC2A2, in the upper portion of the small intestine of KO-GAA mice, indicating that alterations in this transporter are not contributing to the effects observed. It’s likely that other factors are contributing as well. Due to progressive lysosomal/autolysosomal glycogen accumulation within the smooth muscles of the intestine as well as the enteric nervous system, gastrointestinal motility is reduced in Pompe disease, which may alter nutrient absorption [22–24]. Pompe mice also had smaller villi, suggesting a reduced surface area for nutrient absorption. Another factor may be the enterocyte itself. The impact of Pompe disease on enterocyte biology is not well understood. Enterocytes absorb monosaccharides including glucose and fructose [20]. Substrates not used for local energy needs are thought to immediately be transported into the portal circulation [20], but autophagy is highly active in enterocytes [25] thus glycogen accumulation within lysosomes/autolysosomes within the enterocyte may alter other metabolic processes including nutrient absorption or transporter expression, although the transporters we measured were not altered. Future research should explore how Western diets impact the gut to modify macronutrient feces in Pompe disease.

The kidney is composed of two distinct areas including the renal medulla, which is the inner region of the kidney that is surrounded by the outer layer called the renal cortex [26]. Filtered glucose is reabsorbed in the proximal tubule of the renal cortex and either returned to systemic circulation or used as an energy source in other tubular segments of the kidney [27]. In our model, KO-GAA did not alter kidney glycogen content, yet SGLT2 protein was reduced. It is not clear why this occurred but may be due to factors or signals from other tissues affected by Pompe disease. Nevertheless, this suggests that kidneys from KO-GAA mice may inefficiently reabsorb glucose which may contribute to the reduced body weight gain observed when fed hypercaloric diets.

Despite reduced body weight gain in response to a hypercaloric diet (WD or hyperphagia in db/db mice), Pompe disease mice had a similar metabolic profile (i.e. hepatic steatosis, glucose intolerance, insulin resistance) compared to Wt mice on a hypercaloric diet. This may be due to reduced lean mass, particularly skeletal muscle mass [3,28,29]. Consistent with our mouse model, previous work has shown that Pompe disease reduces lean mass, and particularly muscle mass [28]. Excess lysosomal/autolysosomal glycogen accumulation impairs mechanistic target of rapamycin signaling [28], a key protein involved in protein homeostasis, which contributes to reduced muscle mass. Muscle mass is important for metabolic health, as muscle is a major sink for glucose disposal after a meal; therefore less muscle mass will contribute to glucose intolerance. Another new advance this work provides is the increased loss of proteins in the feces of mice with Pompe disease. Dietary protein is an important component and required to maintain lean mass, thus this loss of protein in the feces may also contribute to the reduction in lean mass observed.

This study has some limitations that should be considered. We used a mouse model of Pompe disease where Exon 4 and 5 of the GAA gene were disrupted by inserting Lox P sites [15]. This mouse model is different from other models where Exon 6 of the GAA gene was targeted [3] or mice that harbor the orthologous GAA mutation c.1826dupA (p.Y609*)[30], thus our metabolic phenotype may be different. However, our mice lacked GAA activity in all tissues analyzed, accumulated glycogen in skeletal muscle, heart, and liver tissue, and had an enlarged heart, a phenotype similar to previous models. Other GAA variants alter enzyme activity [31], so no single mouse model fully captures all disease variants and their resulting phenotypes. Another limitation of this study is that we did not directly measure nutrient absorption in the gut; instead we inferred disruption based on increased macronutrients in the feces.

In summary, this study provides the first line of evidence Pompe disease may alter macronutrient absorption in the gut, and that this effect protects against hypercaloric feeding induced obesity. However, this loss of calories in the feces is uncoupled from the metabolic health profile. Future work should address how Pompe disease impacts gut biology during hypercaloric feeding, which may have implications for the management of Pompe disease.

## Material and Methods

### Mice

The Pennington Biomedical Research Center Institutional Animal Care and Use Committee approved the use of mice for these studies. The University of Iowa Institutional Animal Care and Use Committee approved the hyperinsulinemic-euglycemic clamp procedure in mice. Mice with whole-body KO-GAA or Wt littermates were used in this study. All mice were on the C57BL/6J background strain. The KO-GAA model was generated by CRISPR/Cas9 gene editing as previously described [15]. Homozygous GAA knockout was confirmed by genotyping all the mice using the forward primer (5’ to 3’) CAT TGG GTC CCA GAG GTT CC and the reverse primer (5’ to 3’) AGG AAC TGG TCA GCG AAG AA, followed by the digestion of PCR products by the restriction enzyme PsiI-v2 (R0744L, New England Biolabs, Ipswich, MA, USA)[15]. The db/+ mice were purchased from Jackson labs (Strain # 000697) and crossed with KO-GAA mice to generate either Wt x db/+, Wt x db/db, KO-GAA x db/+, or KO-GAA x db/db mice. Genotyping for db/+ or db/db mice was performed as previously described [32].

### Study Design

This study consists of three separate experiments. In experiment one, younger 10-16 week-old KO-GAA and Wt littermates were used and fed a standard chow eucaloric diet (Purina, 5001, **Fig 1**.) since weaning or a eucaloric LFD (TD.180916 Inotiv) starting at 10 weeks of age (**Figure 2**). A subset of mice underwent metabolic testing including glucose tolerance tests, glycerol tolerance tests, and glutamine tolerance tests between 10-12 weeks of age and while fed a chow diet. Additionally, another subset of mice underwent glucose telemetry testing to assess free-living glycemic control starting between 10-12 weeks of age and when fed a chow diet. In other mice, the hyperinsulinemic-euglycemic clamps with tracers was used to measure insulin action and whole-body glucose flux when the mice were 16 weeks of age and after LFD feeding for 8 weeks.

The data for these initial experiments in relatively younger mice is presented in **Figure 1 and 2**. In experiment two, male and female KO-GAA or wildtype littermates were fed a purified WD (TD.0.6415, Inotiv) or an LFD for 12 weeks and starting when they were between 10 to 14 weeks of age (**Figure 3**). Prior to receiving the purified diets, the mice consumed standard rodent chow since weaning. All the mice were weighed weekly during the study. During the 12-week feeding period mice underwent metabolic testing including a glucose tolerance test at week seven, insulin tolerance test at week eight, and glycerol tolerance test at week nine. Body composition was measured by nuclear magnetic resonance at week 10. Indirect calorimetry was performed at week 11. Mice were sacrificed in week 12. In experiment three, KO-GAA mice were crossed into the db/db mouse line. These mice were fed standard chow diets and euthanized at 12 weeks of age. For all experiments, tissue samples were harvested, weighed, flash-frozen in liquid nitrogen, and stored at −80 C. Blood serum was stored at −80 C. Detailed descriptions of these tests are provided below.

### GAA Activity

Heart, liver, and gastrocnemius samples were homogenized in RIPA buffer (89900, Thermo Fisher Scientific, Waltham, Massachusetts, USA) in presence of phosphatase (A32957, Thermo Fisher Scientific) and protease (A32963, Thermo Fisher Scientific) inhibitors. The protein content of the homogenate was measured using a Pierce^TM^ BCA Protein Assay Kit (23225, Thermo Fisher Scientific). GAA activity was measured as previously described by our lab[15,33]. The sample was incubated with 10 mM 4-methyl-umbelliferyl-α-d-glucoside substrate (69591, MilliporeSigma, Saint Louis, Missouri, USA) in a buffer containing 0.1 M citric acid and 0.2 M disodium hydrogen phosphate (pH 4.5) for 60 minutes at 37°C in a black with clear bottom 96-well plate (M33089, ThermoFisher Scientific). After 60 min, the reaction was stopped with a neutralizing buffer containing 368 mM glycine and 445 mM anhydrous sodium carbonate (pH 10.5), after which the fluorescence intensity of each well was measured at excitation-emission 360–440 on a fluorescent plate reader (Agilent BioTek Synergy H1 Hybrid Microplate Reader, Santa Clara, California, USA). Background fluorescence intensity was corrected for by measuring fluorescence intensity in sample free wells and then subtracting this value from the fluorescence intensity of sample wells. The corrected fluorescence intensity of the sample was then normalized to the total protein content of the sample [15,33].

### Body and Organ Weight

The body weight of the mice was measured using a digital small animal scale (Minipet-med, China). For study one, body weight was measured immediately prior to sacrifice. For study two and three, body weight was measured once per week. Organs were weighed using a digital scale (Bonvoisin) and immediately after the mice were euthanized.

### Tolerance Tests

Glucose, insulin, glutamine, or glycerol tolerance tests were performed as previously described [15,34–37]. Mice were fasted for 3 hours before the start of the glucose tolerance test [37], fasted for 2 hours prior to the start of the insulin tolerance test [36,37], and fasted for 5 hours prior to the start of glutamine tolerance test or glycerol tolerance test [37]. For the glucose tolerance test, blood glucose was taken at baseline and 15, 30, 60, and 90 minutes after the oral glucose gavage (dose of 3 mg of glucose per g of bodyweight was administered). For the insulin tolerance test, blood glucose was measured at baseline and 15 and 30 minutes after administering insulin intraperitoneally (dose of 1 – 1.5 U of insulin per kg of bodyweight used). For the glycerol tolerance test, blood glucose was measured at baseline and 15, 30, 45, 60, 90, and 120 (glutamine tolerance test only at 120 minutes) minutes after administering the glutamine or glycerol via intraperitoneal injection (dose of 1 mg of glutamine or glycerol per g of bodyweight used).

### Glucose Telemetry

Data Science International glucose telemetry requires a surgical procedure to insert the glucose sensor into the aortic arch of the carotid artery and the telemetry device subcutaneously. Initially, the mice were placed under anesthesia by isoflurane (1-5% continuous administration) and ophthalmic eye ointment was applied to each eye. Body hair on the neck of the mouse was removed using a mouse clipper and depilatory cream.

Following this, the incision site was scrubbed three times by alternating with alcohol and chlorhexidine scrub. The animal was then positioned in dorsal recumbency on the surgery table (i.e. head closest to the surgeon), the mouses forelimbs were loosely taped to the table, and a midline incision was made through the skin on the neck with small surgical scissors. After separating the submandibular glands, the carotid artery was located along the left side of the trachea and isolated from surrounding tissue using fine tip, curved forceps. Three pieces of 5-0 non-absorbable suture were passed underneath the isolated artery. The most cranial suture was used to permanently ligate the carotid artery while the caudal suture closest to the heart was used to temporarily occlude blood flow so the sensor could be placed. The middle suture was left loose and was later used to hold the sensor in place after cannulation of the artery. A 25-gauge syringe needle was used to make a small incision in the artery, and the sensor was then inserted into the vessel through the small incision made by the needle. Once the sensor was in the artery, the caudal suture closest to the heart was loosened and the sensor was advanced in the artery until the tip was within the aortic arch. Then, a square knot was used to tighten the caudal suture closest to the heart and secure the sensor in place within the artery. A square knot was also used on the middle suture to help hold the sensor in place. A subcutaneous pocket was made on the right side of the animal using hemostats and blunt dissection, and the telemetry device connected to the sensor was inserted into this space. Lastly, the skin incision on the neck was closed using 5-0 absorbable suture, post-surgical analgesia was given (5 mg of carprofen per kg of bodyweight), and anesthesia was discontinued. The mouse was observed at 37°C until they returned to normal behavior after the surgery and then were returned to room temperature. The mice were given 1 week to recover from surgery, after which free-living glycemic control was assessed over the next three weeks. To calibrate the telemetry system both 2-point and 1-point calibrations were performed. The 2-point calibration occurred twice, once at the beginning and once at the end of testing. This included the mice having the end of their tail snipped (only fleshy part cut, not vertebrae) and a baseline blood glucose measurement was taken with a glucometer. Next, mice were orally gavaged (3 mg of glucose per g of bodyweight) and ∼20 min later a second blood glucose sample was measured with a glucometer. In between the 2-point calibrations, a 1-point calibration was performed which included a random tail vein blood glucose measurement. These 1-point calibrations occurred twice per week.

### Hyperinsulinemic-euglycemic clamp with tracers

The hyperinsulinemic-euglycemic clamp with tracer infusion was performed as previously described[38,39] and within the Metabolic Phenotyping Core of the Fraternal Order of Eagles Diabetes Research Center at the University of Iowa. Wt and KO-GAA mice were fed an LFD for six weeks prior to undergoing surgery for the clamp procedure. Surgery was required to place a sterile silicone catheter into the right jugular vein of the mice while they were under anesthesia (0.5-5% isoflurane). Once inserted, the catheter was flushed with 200 U/mL heparin in saline. The free end of the catheter was directed subcutaneously and connected to a small tubing device (in-house preparation) that was placed on the back of the animal. Mice received post-operative care in accordance with IACUC guidelines and recovered for 6-7 days before undergoing hyperinsulinemic-euglycemic clamps [40,41]. Blood for sampling was obtained from tail cut. Mice were fasted for 5 hours prior to starting insulin and glucose infusions (“time 0”). D-[3-^3^H]-glucose reconstituted in saline at the concentration of 0.1 mCi/ml was employed as a glucose flux tracer. Blood samples were collected 20, 10 and 0 minutes before starting insulin and glucose infusions. After the basal period, the infusion of D-[3-^3^H]-glucose rate was increased to 0.2 mCi/min, then the infusion of insulin (dose of 2.5 mU of insulin per kg of body weight) and 50% dextrose was initiated. Blood glucose levels were measured using a glucometer every 10 minutes and the glucose infusion rates were adjusted with the aim to reach and maintain the blood glucose level at 150 mg/dL. Once the desired blood glucose level was stable (typically after 70-110 minutes), a glucose uptake tracer (2-deoxyglucose (2-DG) (14 C) reconstituted in saline was administered over 1 minute. Blood samples from tail-cut were collected every 10 minutes at 80, 90, 100, 110 and 120 minutes. Both basal and clamp blood samples were centrifuged, and plasma was transferred to a fresh tube and stored frozen at −80°C until use. After the clamp period, mice were anaesthetized, tissues of interest were harvested, and frozen until used for processing. Tracer (^3^H and ^14^C) activity were measured using a liquid scintillation counter. The values of ^3^H were used for determination of the relevant glucose turnover parameters (Rd and Ra), while ^14^C values were used for 2DG clearance rate needed for calculating the rate of glucose incorporation into relevant tissues. As is commonly performed, we adjusted for small deviations from steady-state by use of Steele’s equations [42]. The measure of glucose incorporation, called Rg (also called metabolic index, expressed as nM/min/g), was then calculated. Insulin concentration in plasma was measured using a commercial chemiluminescence ELISA kit.

### mRNA abundance

Samples were homogenized in trizol (15596-026, Thermo Fisher Scientific) to extract RNA. RNA concentration and quality were measured with a nanodrop spectrophotometer (Thermo Fisher Scientific). cDNA was synthesized via PCR with Applied Biosystems High-Capacity cDNA Reverse Transcription Kit (4368813, Applied Biosystems). SYBR^TM^ Green Master Mix (A46109, Applied Biosystems) was added to cDNA for the qPCR reaction mix, and qPCR was performed with the QuantStudio^TM^ 6 Pro Real-Time PCR System (Applied Biosystems). The tissue-specific expression of GAA and RPL32 housekeeping gene (Ribosomal Protein L32) was evaluated and analyzed based on the ΔΔCt method where the GAA values were normalized to the expression of RPL32.

### Tissue Glycogen

Tissue samples were homogenized in 1 M HCL. Cellular free glucose was measured using the Wako Autokit Glucose Kit (937-03001, FUJIFILM, Lexington, MA, USA). For glycogen measurement, samples in 1 M HCl were heated at 95 C for one hour to degrade glycogen into glucose, and then the glucose was measured with the Wako Autokit Glucose Kit (937-03001, FUJIFILM). Free glucose and glycogen were quantified based on glucose and glycogen standard curves. To make the glycogen measurement more accurate, the free glucose absorbance values in the glycogen samples were subtracted out. This was done by subtracting the absorbance values of the free glucose values from the absorbance values of the glycogen values. This calculation was performed prior to using the glycogen standard curve to estimate glycogen values.

### Histology

Liver, duodenum, and kidney sections were fixed in 10% formalin (HT501128, Millipore Sigma, Burlington, MA, USA) overnight and then paraffin-embedded for PAS, D-PAS, D-PAS, H&E, or Trichrome staining in the Cell Biology and Bioimaging Core at Pennington Biomedical Research Center as previously described [15,43,44].

### Body Weight and Composition

A digital pet scale for small animals (Mindpet-med, China) was used to measure the body weight of the animals on a weekly basis. Body composition, including fat mass, fluid mass, and lean mass, was assessed with a Minispec LF90 Series TD-NMR System (Bruker Minispec LF90, Bruker, Karlsruhe, Germany).

### Liver Triglycerides

Tissue samples were homogenized in type 1 ultrapure water, and lipids were extracted with either methyl tert-butyl ether or chloroform:methanol (2:1). The methyl tert-butyl ether or chloroform were evaporated under a dry nitrogen blower, and lipids were resuspended in isopropanol with 1% Triton-X100. Liver triglycerides were measured using the MedTest Dx Pointe Triglyceride (GPO) (Liquid) Reagent Set (23666410, HORIBA, Canton, MI, USA) and normalized to tissue weight.

### Oxygen Consumption, Substrate Oxidation, Physical Activity, Food Intake, and Water Intake

Oxygen consumption, energy expenditure, respiratory exchange ratio (RER), physical activity, and food and water intake were measured with Promethion Metabolic Cages (Sable Systems International, Las Vegas, Nevada, USA) for ∼75 hours. After ∼55 hours of being tested within the Promethion system, the mice were fasted for approximately 17 hours, after which they were re-fed. Mice were first acclimated to the Promethion cages by being individually housed in the cages five days prior to the experiment. RER was obtained from the ratio between carbon dioxide production and oxygen consumption. The 12 hour light and 12 h dark cycles were separately analyzed.

### Feces Macronutrient Analysis

Mouse feces were collected from the bottom of the cage of Western diet fed mice and frozen at −20°C until analysis. Prior to analysis, the feces were weighed and all data thereafter were normalized to feces weight. For triglycerides, lipids were first extracted from the feces using chloroform:methanol. After chloroform was evaporated and lipids were dried down by nitrogen, the dry lipids were re-suspended in 1% triton-X 100 in isopropanol and triglycerides were measured using a MedTest Dx Pointe Triglyceride (GPO) (Liquid) Reagent Set (23666410, HORIBA). For glucose and complex carbohydrates, feces were first homogenized in 1 M HCL. To measure free glucose in the feces, the sample was spun for 10 min at 12,000 g to pellet any debris, and then a Wako Autokit Glucose Kit (937-03001, FUJIFILM) was used to measure free glucose in the supernatant. For the complex carbohydrate samples, the samples were first heated for 1 h at 95°C to allow the acid and heat to degrade any complex carbohydrates into free glucose. Next, the samples were cooled and then spun for 10 min at 12,000 g to pellet any debris. The Wako Autokit Glucose Kit was used to measure free glucose in the supernatant. The amount of free glucose from the non-heated samples was subtracted from the amount of glucose after the samples were heated to get a true amount of free glucose released from complex carbohydrate. In the heated samples, protein was also measured using a Pierce BCA Protein Assay Kit (23227, ThermoFisher Scientific).

### Metabolomics

Liver metabolomics for the assessment of bile acids was performed within the Center for Metabolomics and Proteomics at the University of Minnesota. The biocrates’ MxP® Quant 500 XL kit (Biocrates Life Sciences AG, Innsbruck, Austria) was used for MS-based metabolomics. Liver samples from chow fed male mice were put into 0.5 mL Precellys® CK14 (2mL Precellys® CKMix) soft tissue lysis tubes and diluted 3-fold with cold isopropanol. Samples were homogenized using a Precellys® bead beater set to 0°C 4 times for 10 seconds at 8,000 rpm with 20 second pauses between pulses. Samples were centrifuged for 5 min at 10,000 x g at 4°C and the supernatant was transferred to a new vial. Next, 10 µL of sample extract was loaded onto well inserts previously impregnated with internal standard and dried using a positive pressure manifold. Predetermined metabolite classes were derivatized using 50 µL of 1:1:1:0.16 water:EtOH:pyridine:phenyl isothiocyanate (v/v/v/v) solution. The wells were incubated for 1 hour at room temperature, after which they were dried for 1 hour using the positive pressure manifold. Metabolites were extracted from wells using 300 µL of 5 mM ammonium acetate in MeOH solution and the positive pressure manifold. 150 µL of extract was diluted 1:1 with water prior to LC-MS/MS analysis. Analytical separation and detection were performed on an Agilent 1290 Infinity II UHPLC coupled to an Agilent 6495C mass spectrometer. LC-MS/MS data was acquired in the “dynamic MRM” mode with 1 min acquisition windows in positive and negative ESI modes. Analytes were separated using a biocrates column. The mobile phase consisted of A: water with 0.2% formic acid (v/v) and B: acetonitrile with 0.2% formic acid (v/v). The column compartment was held at 50 °C.

### Western Blotting

Western blotting was performed as previously described[33–35,43–45]. The primary antibodies SLC6A19 (27575-1-AP, Protein Tech, Rosemont, IL), CD36 (32731-1-AP, Protein Tech, Rosemont, IL), SLC2A2 (20436-1-AP, Protein Tech, Rosemont, IL), and SGLT2 (24654-1-AP, Protein Tech, Rosemont, IL) were used. The appropriate secondary antibody was used, and the blots were imaged using a LI-COR Odyssey Fc Imager (LI-COR Biosciences, Lincoln, NE, USA).

### Statistics and Graph Generation

GraphPad Prism 11.1.0 was used to generate graphs and run analyses. To compare differences between two groups, unpaired t-tests were used. To compare differences between four groups, ordinary one-way or two-way ANOVA’s with follow-up post hoc tests were used. Statistical significance was set at P ≤ 0.05. Data are presented as the mean ± S.D. BioRender software was used to generate the graphical abstract and study design figure presented in Figure 3.

## Acknowledgements

We thank David Burk, Stephanie Wong, Shirley Ennis, and Heidi Batdorf at Pennington Biomedical Research Center for helping with tissue H&E, Trichrome, and PAS staining. We thank Mara Mashek at the University of Minnesota for helping with some animal experiments. We thank the Fraternal Order of Eagles Diabetes Research Center Metabolic Phenotyping Core Facility for performing the hyperinsulinemic-euglycemic clamp procedure. The work was partially supported by National Institute of health grants DK125258 and GM154665 awarded to TDH. Author Contributions: MCM: Data generation and interpretation, data visualization, figure preparation, manuscript writing, CPM: Data generation and interpretation, data visualization, figure preparation, manuscript editing, DGM: Study conception, provided resources for some experiments, manuscript editing, WJG: Data generation and interpretation, manuscript editing, KJB: Data generation and interpretation, manuscript editing, CRG: Data generation and interpretation, manuscript editing, TDH: Study conception, design of experiments, data generation and interpretation, data visualization, figure preparation, manuscript writing.

## Data Availability

All data generated and analyzed during this study are included in this article. Raw datasets from the current study are available from the corresponding author on reasonable request.

